# An interplay of sexual, social and natural selection drives global patterns of avian sex differences

**DOI:** 10.64898/2026.12.07.771906

**Authors:** Robert A. Barber, Alex L. Pigot, Joseph A. Tobias

## Abstract

Widespread morphological differences between female and male animals – known as sexual size dimorphism (SSD) – are often assumed to arise from sexual selection. However, the relative role of natural selection and social competition in shaping sex differences remains unclear, particularly at a macroevolutionary scale. Here, we present a global dataset of morphological sex differences for 9214 bird species, focusing on four traits (beak, tarsus, wing and tail) with different functions. Sexual selection, inferred from mating systems, was the strongest predictor of SSD, although its effect was weakened in species with more intense social selection and female-female competition, inferred from year-round territoriality. Natural selection both promoted and constrained SSD: species with more predatory diets were more dimorphic in trophic traits (beak and tarsus), whereas species with more aerial lifestyles were less dimorphic in their adaptations for flight (wing length). Our findings reveal that SSD arises from a complex interplay of factors, extending beyond sexual selection and varying in effect across different anatomical features according to their primary ecological or behavioural function. Morphological sex differences should therefore be interpreted in the context of multiple selection pressures and constraints, including flight adaptation, female aggression, and intersexual competition for food.

## INTRODUCTION

Sexual size dimorphism (SSD) – the difference in body size between males and females – has been a prominent feature of the animal kingdom for over 400 million years, occurring widely from crustaceans to humans^1–3^. Although morphological sex differences are common in many taxonomic groups, the degree of SSD is highly variable across species, from sexual monomorphism to extreme size dimorphism. The extent of this variation remains poorly understood, with many studies reporting mixed or inconclusive support for an array of potential evolutionary drivers, the most prominent of which is sexual selection^4–9^.

The link between sexual selection and SSD is widely proposed^10^ and seems likely given the pervasive evidence of Darwinian sex roles across the animal kingdom^11^. Sexual selection predicts increased SSD in species with a greater variance in mating success, typically with males evolving a larger size to competitively exclude rivals and attract additional mates^10,12,13^. In support of this general idea, previous empirical studies have shown that polygamy is strongly associated with SSD in numerous taxa^1,8,13–16^. However, recent research paints a more nuanced picture, revealing that sexual selection alone is unable to predict how sex differences vary among species^4,17,18^. Similarly, the finding that polygamous species have high rates of monomorphism suggests that sexual selection is a partial answer at best^19^. The main alternative hypotheses involve social or ecological selection highlighting the need to reconsider interspecific sex differences in the wider context of ecological adaptation and social competition^20–22^.

Non-sexual forms of social selection can, in theory, shape the outcomes of body size evolution. For example, competition for non-sexual resources^23^ may reduce SSD when individuals of both sexes benefit from larger size in intraspecific competition, regardless of the resource at stake^22,24^. This type of selection is particularly relevant to females, who are less likely to compete for mating opportunities, but often compete for food, territories or other non-sexual resources, driving the evolution of female status signals and fighting ability^25–28^. According to this hypothesis, increased intensity of social competition in females will tend to decrease or remove SSD^22,29^. The effect of social selection on female body size may help to explain why territorial group-living species have lower SSD than related species which do not live in stable territorial groups^30,31^. However, although empirical studies suggest that competition among females promotes the evolution of female weapons and ornaments^22,24,32^, few studies have assessed the implications of social selection for sex differences in body size.

Turning to ecological factors, these are generally framed as constraints rather than drivers of SSD. In particular, ecological constraints can shape sex differences when species are inherently limited in body size variation. Aerial, aquatic and arboreal species, for example, may be constrained to certain size optima^33,34^, potentially limiting the scope for SSD to evolve. Conversely, when morphological constraints disproportionately affect one sex, SSD may increase. For example, in mammals with large bodies, such as primates or ungulates, females may be limited in size by the pressure to mature quickly and produce offspring^35^. This female-specific cost may explain why larger animal species tend to have more pronounced male-biased SSD, i.e. Rensch’s rule^36^.

In some cases, the evolution of SSD may be driven by natural selection in the form of ecological adaptation. This idea centres on the niche divergence hypothesis^37,38^, which suggests that strong competition for food could promote sex differences in trophic traits to reduce intersexual competition. In birds, sexual dimorphism in beak size or shape has been shown to reflect divergent trophic niches in a few species, including hummingbirds^39^ and woodhoopoes^40^, suggesting that similar intra-specific forms of ecological character displacement may promote SSD. Broader support for this hypothesis is currently lacking, although recent studies have revealed that mammal species with carnivorous diets tend to have the highest rates of overall SSD^6,30^, perhaps because individuals at higher trophic levels face stronger competition for resources^41,42^.

Few studies have explicitly considered the role of social selection in driving or constraining SSD, while most analyses focusing on ecological selection conclude that sexual niche divergence plays only a minor role in explaining interspecific sex differences^20,43^. Similarly, previous work testing the role of sexual selection has mostly been limited in geographical and taxonomic scope by the availability of data on sexual selection. However, the publication of global trait datasets offers a new opportunity to test all hypotheses concurrently at massive scale based on comprehensive information about morphology, social competition, trophic ecology and sexual selection^44–46^. In combination, these data-rich resources allow a deeper dive into the variation of SSD across different species traits, providing an explicit test of key hypotheses^47^.

To unravel how sexual, social, and natural selection contribute to broad-scale interspecific variation of SSD, we compiled data on the size of four morphological traits (beaks, tarsus, wings and tails) in males and females of 9214 bird species worldwide. Wing length is widely used as an index of overall body size in comparative studies of avian SSD^21,48,49^. However, our approach allows us to go beyond the limitations of most previous analyses, which tend to focus on a single axis of size variation. Instead, we explicitly test whether different selection pressures show a varying signal of dimorphism across different aspects of a species’ morphology with different functions.

The avian beak is the primary apparatus used by birds to acquire food, while the tarsus is also predictive of overall foraging strategy and microhabitat^34,50,51^. The length and shape of bird beaks, in particular, can evolve rapidly in response to changes in diet and food type^52,53^. Beaks and tarsi should therefore respond to ecological adaptation, providing a test of intraspecific niche divergence in the context of trophic competition. In comparison, wing shape is strongly linked to flight efficiency and aerial lifestyle^54^, allowing us to test whether optimisation for efficient flight predicts the extent of size dimorphism, particularly in flight-related traits such as wing length. Finally, tail length in birds is highly labile, often functioning as an ornament or status signal^12^, providing insight into the role of sexual and social selection.

After compiling and integrating these global-scale datasets, we used multivariate phylogenetic models to test four major hypotheses (Fig. 1):

1. Sexual selection increases SSD due to mate competition and female choice.
2. Social selection decreases SSD due to intra-sexual competition in both sexes.
3. Natural selection in predatory species increases SSD due to resource competition between sexes.
4. Natural selection in highly aerial species constrains SSD via strong canalisation and stabilising selection for optimal flight performance.

**Fig. 1.**
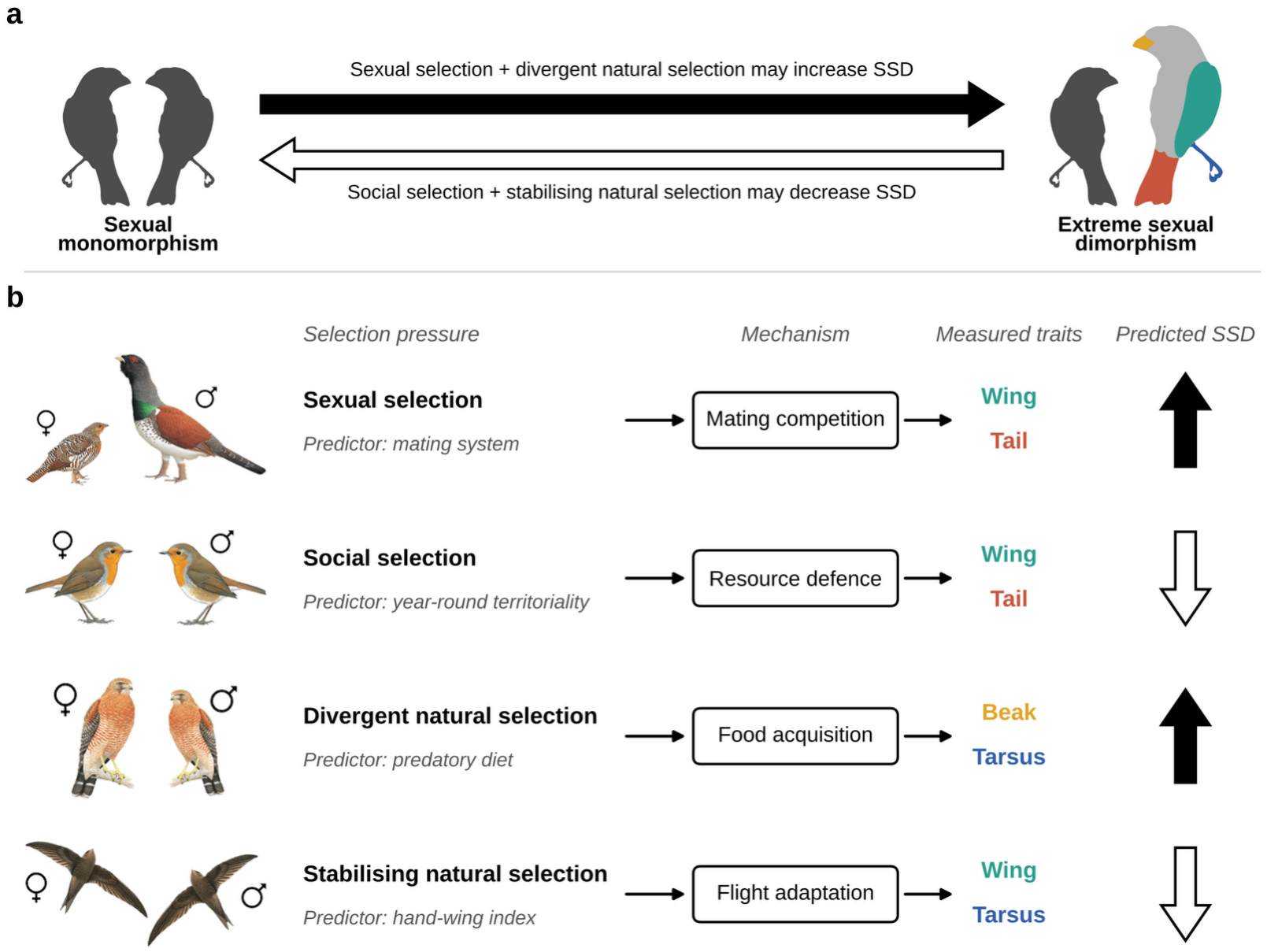
| Conceptual framework linking selection pressures to sexual size dimorphism (SSD) in birds. (a) All bird species can be placed on a gradient between sexual monomorphism and extreme dimorphism. Drivers of SSD include sexual selection via intra-sexual competition and mate choice, or divergent natural selection, including foraging niche divergence to reduce inter-sexual competition. SSD may be decreased by stabilising natural selection imposed by physical constraints, such as in species with highly aerial lifestyles and adapted for aerodynamic flight. Similarly, social selection may decrease SSD if intra-sexual competition extends to females (e.g. species with pair territoriality or strong female-female competition), in which case both males and females will be selected for social dominance and larger body size. (b) Examples of four proposed mechanisms driving SSD, with explicit links to four morphological traits, colour-coded on the right-hand side of panel a. We assess the relative contribution of different mechanisms by focusing on fluctuations in SSD across this set of four traits, each with particular functions. Bird images in (b) are reproduced with permission from Birds of the World (Cornell Lab of Ornithology; see acknowledgements for individual image credits).

By evaluating these hypotheses in a single model, while controlling for morphological constraints imposed by overall body size (Fig. 1), our analyses provide fresh insight into the fundamental evolutionary drivers of sex differences operating across a major taxonomic group.

## METHODS

### Estimating dimorphism

Most previous studies conclude or assume that male birds are larger than females on average^9,21^ but this may reflect biased sampling from the temperate zone, where avian sexual selection is strongest^44^. Therefore, we begin by examining whether dimorphism across morphological traits is biased towards males or females. To assess variation in size dimorphism across different morphological features, we used average linear measurements for beak, tarsus, wing and tail collected from museum specimens and live birds. We included all species with at least one trait measurement from both male and female in the AVONET database^46^, using specimens aligned to the eBird/Clements taxonomy^55^. To increase sample size, we targeted species missing one sex by measuring 169 additional specimens in the Natural History Museum (Tring, UK), and the Muséum National d’Histoire Naturelle (Paris, France). The final dataset contained measurements of 72,995 individuals from 9214 bird species, representing 246 of 249 avian families (Fig. 2a). This dataset allowed us to calculate trait size per sex from average samples of 4.7 males and 3.2 females per species. Given that morphometric data was patchy for some specimens, the sample sizes in our models were slightly lower, varying from 9045 species (beak length) to 9202 species (wing length) (Table S1). AVONET^46^ did not contain information on the sex of individual birds measured, so this study provides a novel template for future analyses of SSD in birds.

**Fig. 2.**
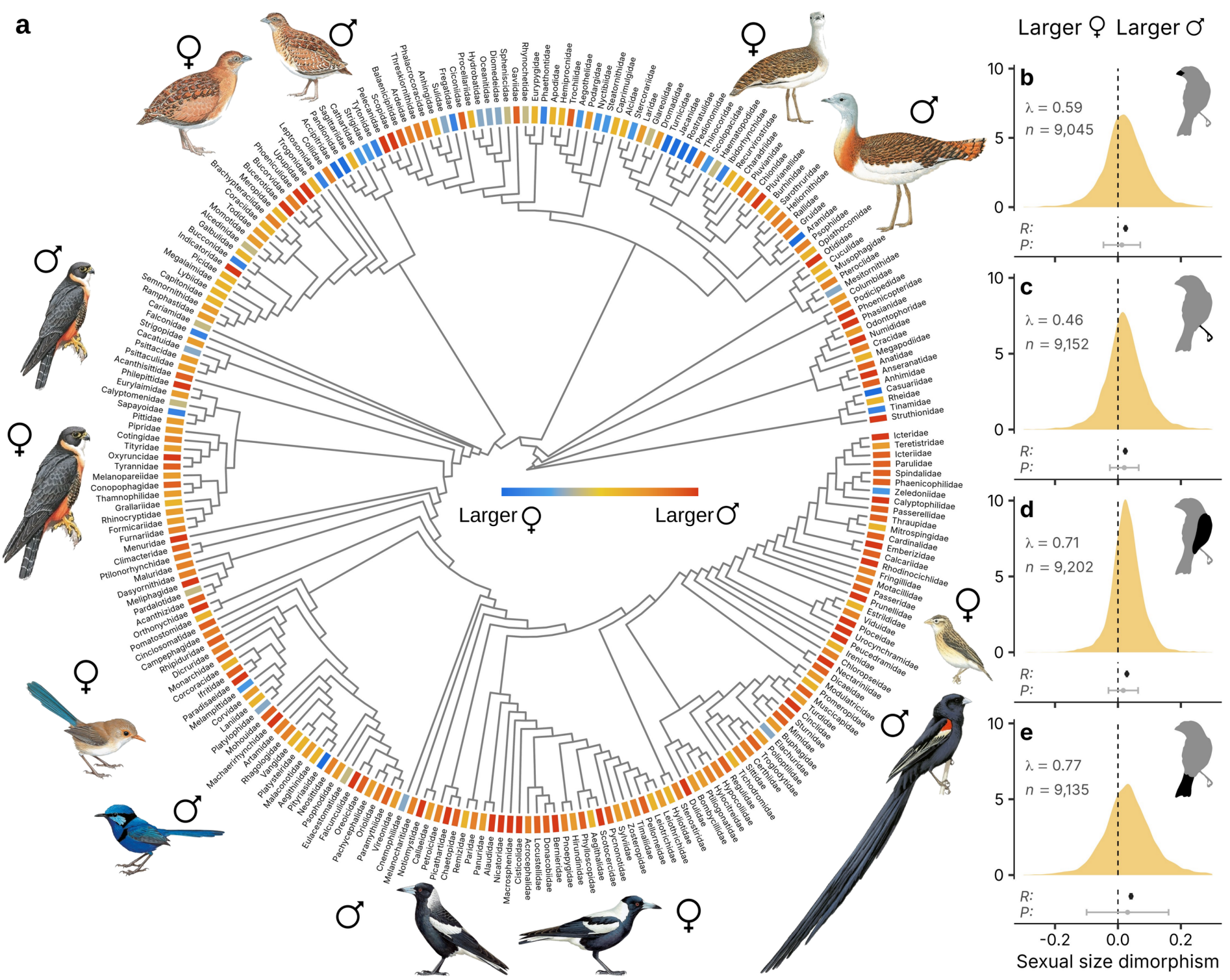
| Variable magnitude and direction of sexual size dimorphism (SSD) in birds. (a) Occurrence of wing length SSD across 9189 avian species representing 245 of 249 families. Phylogram shows a majority-rule consensus of 100 trees from McTavish *et al.*^66^. Coloured bars represent mean wing length SSD for each family, with females larger than males (blue) and vice versa (red). To reduce the effect of outliers, mean SSD was partitioned into five equally sized bins either side of zero (monomorphism), thus colours represent relative dimorphism rather than absolute values. (b-e) Species density distributions of SSD for (b) Beak, (c) Tarsus, (d) Wing and (e) Tail. Dashed vertical lines = monomorphism; negative values = female-biased SSD; positive values = male-biased SSD. Below each distribution, points show mean SSD with 95% confidence intervals, estimated from raw species values using one-sample t-tests (*R*) and from intercept-only phylogenetic models fitted to 100 trees (*P*). λ = phylogenetic signal; *n* = number of species. To aid visualisation, x axes are truncated at ±0.3. Bird images illustrate (a) male-biased SSD, female-biased SSD and size monomorphism; and (b–e) focal traits (highlighted in black). Bird images in (a) are reproduced with permission from Birds of the World (Cornell Lab of Ornithology; see acknowledgements for individual image credits).

To estimate the extent of SSD for each species, we took the natural logarithm of the ratio between mean male size and female size for each trait separately:

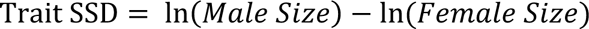

The strength of this method is that it avoids the statistical disadvantages of ratios (e.g. bounded and skewed distributions), and instead creates a metric that is both symmetrical and directional^56^. Consequently, dimorphism is centred on zero, with positive values indicating male-biased SSD, and negative values indicating female-biased SSD. To determine whether linear measurements of traits provide an adequate proxy for total body mass SSD, we assessed the correlation between all four traits and body mass, using species averages reported in AVONET^46^. After taking natural logarithms to account for allometric scaling, we found that wing length showed the strongest correlation with body mass (Fig. S1; *n* = 9197 species, *r* = 0.94), serving as a valid proxy for body mass SSD.

### Ecological and behavioural traits

To assess potential drivers and constraints on dimorphism, we selected four ecological and behavioural traits predicted to influence SSD: mating system, strong year-round territoriality, diet, and flight efficiency (hand-wing index).

We extracted mating system scores from a global dataset estimating the degree of polygamy and extra-pair copulation in all bird species, reflecting the intensity of sexual selection^44^. Scores range from 0 (strict monogamy) to 4 (extreme polygamy). Unlike previous bidirectional sexual selection scores (e.g.^57^), the scores we use are unidirectional, providing an estimate of divergent sexual selection independent of sex. In other words, polyandry and polygynandry are considered equivalent to polygyny to capture the overall strength of mate choice.

We obtained classification of territorial behaviour from Tobias *et al.*^58^ and adapted it to reflect variation in the strength of social competition, following previous studies^44,59^. Specifically, we grouped non-territorial species and those with weak or seasonal territoriality into a category associated with low levels of social selection, and compared these to species with strong year-round territoriality. The defence of year-round territories is associated with elevated aggression in both males and females for non-sexual resources, including non-breeding territories^58,60^, providing a test of the hypothesis that strong social selection in both sexes should reduce SSD. We updated territoriality scores to recent Clements/eBird taxonomy using a published taxonomic crosswalk^44^ and applying the same rules used for mating system scores. That is, newly split species inherited the score of their parent species, and newly lumped species took the score of the nominate parent species^44^.

We extracted diet composition data for all bird species from AVONICHE^45^, and calculated the percentage of each species’ diet obtained through predation (invertebrates, vertebrates, aquatic prey) to permit a preliminary test of the ecological niche divergence hypothesis. Specifically, we assumed that species relying more heavily on predation have elevated levels of intraspecific competition for scarce prey^41,42,61^. We therefore compared SSD of specialist predators against that of primary consumers (frugivores, granivores, nectarivores, herbivores) and other groups with reduced levels of intraspecific competition (scavengers). If competition for food is a limiting factor in predator populations, this may promote niche differentiation between the sexes^6,62^. In contrast, herbivores and scavengers are less limited by food abundance, and therefore individuals of both sexes are more likely to share a single optimal niche without SSD.

To assess the role of natural selection in constraining SSD, we focused on the effects of high optimisation for aerial lifestyles. To do this, we included hand-wing index (HWI), a measure of wing elongation that correlates with flight efficiency, dispersal ability and aerial foraging strategies^54,63^. Because flight is the most costly form of locomotion in birds^64^, we expect strong physiological limits to dimorphism in species with high HWI. In particular, we expect that high HWI will be predominantly associated with lower SSD in wing length itself, allowing us to test how the role of natural selection varies across multiple traits.

To compare categorical and continuous variables, we converted territoriality into a binary variable (described above), and scaled all continuous predictors by two standard deviations^65^. In addition, we included species-level mean body mass to control for the allometric scaling of SSD predicted by Rensch’s Rule.

### Phylogenetic analysis

After combining morphological and ecological data, our models contained up to 9189 species. To account for evolutionary non-independence among species, we incorporated phylogenetic information from the global avian phylogeny of McTavish *et al.*^66^, aligned to the Clements v2021 taxonomy, using a sample of 100 dated trees to account for phylogenetic uncertainty. Each model was fitted to all 100 trees, and estimates were pooled across trees using Rubin’s rules, which combine within-tree and between-tree variance^67^. Before conducting analyses, we assessed the best fitting evolutionary model by comparing intercept-only models under Brownian motion, Pagel’s λ, Ornstein–Uhlenbeck, early burst, κ and δ models of evolution, fitted with *phylolm*^68^. We found that lambda models were the best fit for both directional and absolute dimorphism (Table S2-S3) and therefore implemented a lambda model of evolution in all subsequent phylogenetic analyses.

To evaluate the predominant direction of dimorphism in birds, we used non-phylogenetic one-sample t-tests to determine if the SSD distribution for each trait was significantly different from zero, with a significant positive or negative effect indicating male or female-biased dimorphism, respectively. To assess whether the distribution of SSD was influenced by phylogeny, we subsequently ran intercept-only phylogenetic linear models with estimates and 95% confidence intervals pooled across the 100 trees.

To provide further insight into the role of different selection processes, we examined whether SSD is correlated across the four morphological traits. A tight correlation would suggest indirect selection for total size, whereas weak correlations would suggest independent selection acting on different traits according to their function. For instance, if beak SSD is highly correlated with wing SSD, this would suggest that divergence in feeding traits is simply a consequence of differences in body mass rather than niche segregation. To calculate correlations consistently, we restricted our sample to a dataset of 8966 species with complete sex-difference data for all traits. First, we assessed correlations between traits using pairwise Pearson correlation coefficients. We then calculated phylogenetic correlations (λr), which account for shared ancestry, by estimating Pagel’s λ for each pair of traits and calculating the correlation between their evolutionary changes on the λ-transformed tree^68^.

To assess the ecological drivers of SSD, we ran separate phylogenetic linear models for each of the four morphological traits, with a suite of ecological traits as explanatory variables. Body mass was natural logged before scaling to minimise skew and to reduce the effect of outliers. To test whether social selection modifies the effect of sexual selection on SSD, we also included an interaction between mating system and year-round territoriality. Variance Inflation Factors were all below 3, therefore collinearity between predictors should not affect model interpretation.

We note that strong sexual selection on males does not always lead to an increase in male size, with factors such as adaptation to aerial displays sometimes driving a reduction in size^69,70^. Moreover, the ecological niche divergence (resource division) hypothesis makes no assumptions as to the direction of SSD. We therefore converted our response variable (trait SSD) into absolute values reflecting the extent of SSD rather than the direction of SSD.

We square rooted all response variables before analysis to approximate normal distributions. To determine the variation explained by phylogeny and predictors individually, we calculated partial *R*^2^ values for each model using the R package *rr2*^71^.

### Sensitivity analyses

The quality of data varies across species in global analyses, with high-quality information biased towards common species in better studied parts of the world. In particular, our results could have been impacted by (i) a bias towards male specimens in museum collections, (ii) low or unequal sample sizes used to calculate SSD for each species, and (iii) incomplete or inaccurate ecological trait data.

To address the first two issues, we constructed a conservative dataset by removing species with highly skewed sex ratios among specimens (male proportion outside 0.2–0.8, Fig. S2-3; see Supplementary Methods for detailed description) or less than two individuals per sex. We then repeated our analyses fitting evolutionary models to this reduced dataset (*n* = 7134 species), estimating mean SSD across traits, and assessing the correlation between trait SSDs.

To investigate the effect of uncertainty in ecological trait data, we followed previous studies^44,58^ in scoring each behavioural trait on a four-point confidence scale from lowest certainty (1) to highest certainty (4). A score of 4 indicates trait data supported by direct published information whereas 3 indicates high-confidence data based on inference from field observations coupled with contextual evidence. For example, species lacking published studies were scored 3 for certainty when they belonged to taxonomic groups with consistent behaviour well documented in closely related species. Lower certainty scores (1-2) were given to species with poor-quality data and less consistent traits among relatives. Diet, body mass, and HWI were not assigned certainty scores because these data derive from direct morphological measurements and standardised dietary classifications^45,46^. We excluded all species with low-confidence scores (1-2) for mating system or territoriality, yielding a reduced set of 5104 species with high-quality morphometric and behavioural data. Results were qualitatively similar across all analyses (Tables S1–7; Fig. S4–5), so we report models using the full dataset of 9201 species.

## RESULTS

### Global patterns of avian sexual dimorphism

Based on estimates of dimorphism across 9214 bird species, we found that uncorrected average SSD was significantly male-biased in all four traits (Fig. 2; Table S1). However, we also found that the direction of SSD is highly variable across the avian radiation (Fig. 2a): species-rich passerine families tend to have male-biased SSD, whereas both male- and female-biased SSD are common in non-passerine families.

The clustered distribution of male-biased SSD in the largest avian order (passerines) suggests that the common perception of male-biased SSD in birds may be an illusion created by the tendency to conduct research on passerine species, or in other species-rich clades with male-biased dimorphism. When we tested this by controlling for phylogenetic relationships across all 246 bird families sampled, we found that mean estimates of SSD were not significantly different from zero (Fig. 2b-e). In all four morphological traits, monomorphism predominated, and large SSD values were rare, occurring roughly equally as male-biased or female-biased size dimorphism (Fig. 2b-e). In other words, there is no consistent tendency for males to be larger than females when accounting for phylogenetic relationships across the entire avian radiation. The degree of male-biased SSD was greatest in tail length, perhaps driven by widespread elongation of male tail feathers in polygamous bird species.

### Evaluating correlations in trait dimorphism

When we analysed trait dimorphism for all species with a complete sample of trait data (*n* = 8966 species), we found that SSD was significantly correlated across all traits (Fig. 3). However, correlations were variable and generally weak, particularly after accounting for phylogenetic relationships. The weakness of these correlations could be caused by uncertain size estimates arising from low sampling. In line with this view, the strength of between-trait correlations increased marginally when we re-ran our analysis on a subset of species with deeper sampling for morphological data (*n* = 7134). However, even these conservative analyses generated moderate correlations at best (Fig. S4), suggesting that SSD of different traits does not simply reflect indirect selection for overall size. Instead, it is likely that each trait differs in the specific selection pressures shaping morphological sex differences, with selective mechanisms potentially varying in relation to the ecological function of particular traits. In support of this idea, the strongest correlation was between wing and tail SSD (r = 0.42, λr = 0.35, p < 0.001), two traits with shared roles in flight and display. This is unlikely to reflect overall size alone, as tail length is the trait least correlated with body mass (Fig. S1). More generally, all traits showed only weak to moderate correlations (r = 0.15-0.42), suggesting that SSD in one trait is not simply a by-product of selection on overall size.

**Fig. 3.**
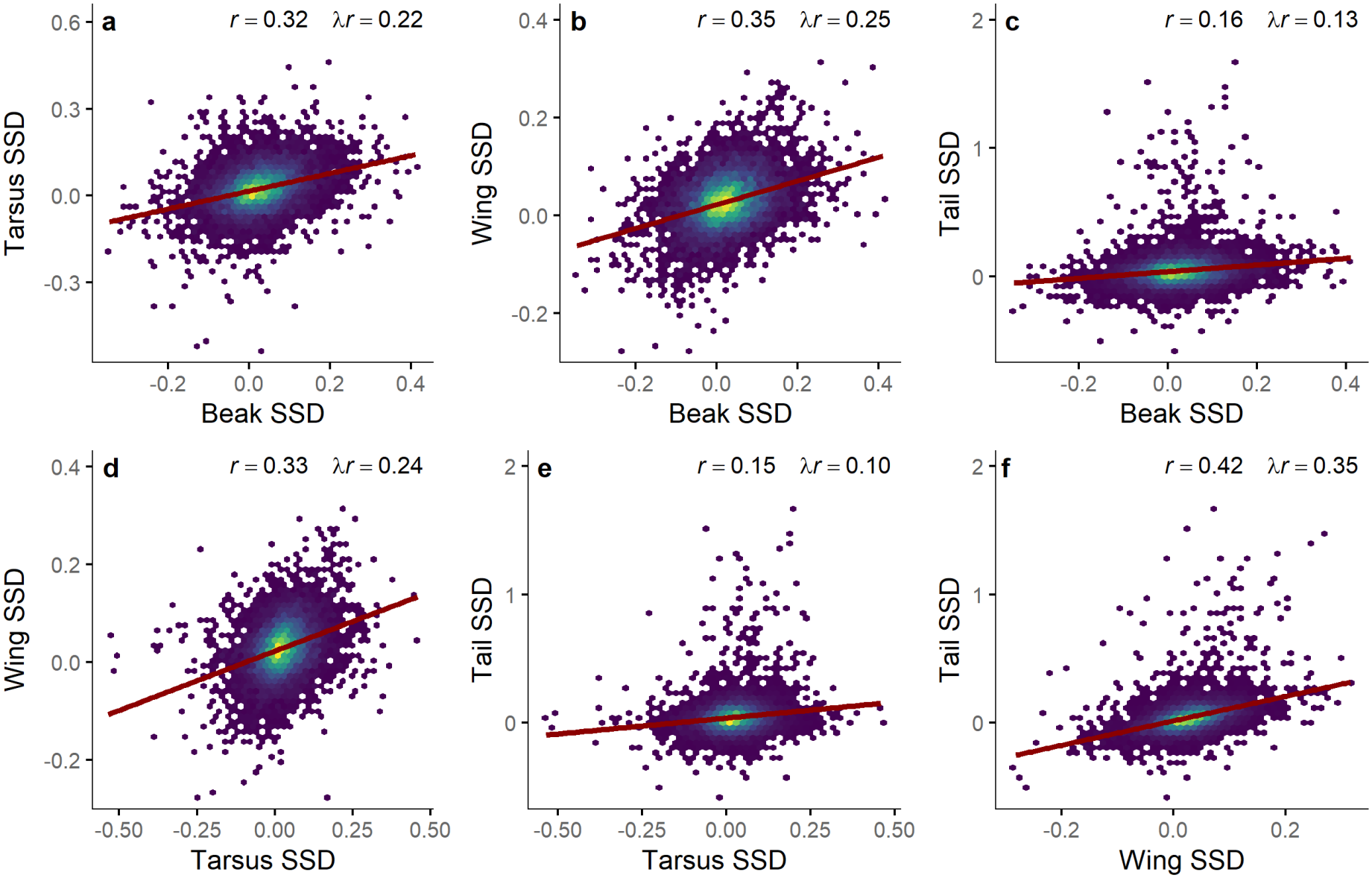
| Correlations between sexual size dimorphism (SSD) of different morphological traits in birds. (a-f) Pairwise relationships between SSD in beak, tarsus, wing, and tail length are shown across 8966 bird species as hex-bin scatter plots coloured by species density, with the red line indicating the linear regression. Correlation coefficients are calculated using both raw SSD (***r***), and after accounting for phylogenetic relationships between species (**λ*r***), with phylogenetic correlations averaged across 100 trees^66^. All correlations are statistically significant (*p* < 0.001), though relatively weak overall, with tail SSD showing the lowest correlations with beak and tarsus traits. Two species (*Euplectes progne* and *Nisaetus cirrhatus*) were removed from scatter plots as outliers to aid visualisation, but are included in the calculation of correlation statistics.

### Drivers of sexual dimorphism

Phylogenetic linear models revealed variation in the contribution of sexual, social and natural selection to SSD (Fig. 4; Table S5). Sexual selection was a strong predictor of SSD, with significant positive effects on tarsus, wing, and tail SSD (Fig. 4). In line with our expectations, wing and tail SSD had the strongest responses to sexual selection (wing: β = 0.208 ± 0.035, *p* < 0.001; tail: β = 0.195 ± 0.036, *p* < 0.001) with wide overlap in their confidence intervals. In comparison, sexual selection had weaker effects on both beak (non-significant; *β* = 0.008 ± 0.035, *p* = 0.812) and tarsus SSD (*β* = 0.129 ± 0.033, *p* < 0.001), as expected given their reduced function in reproductive behaviour and mate choice.

**Fig. 4.**
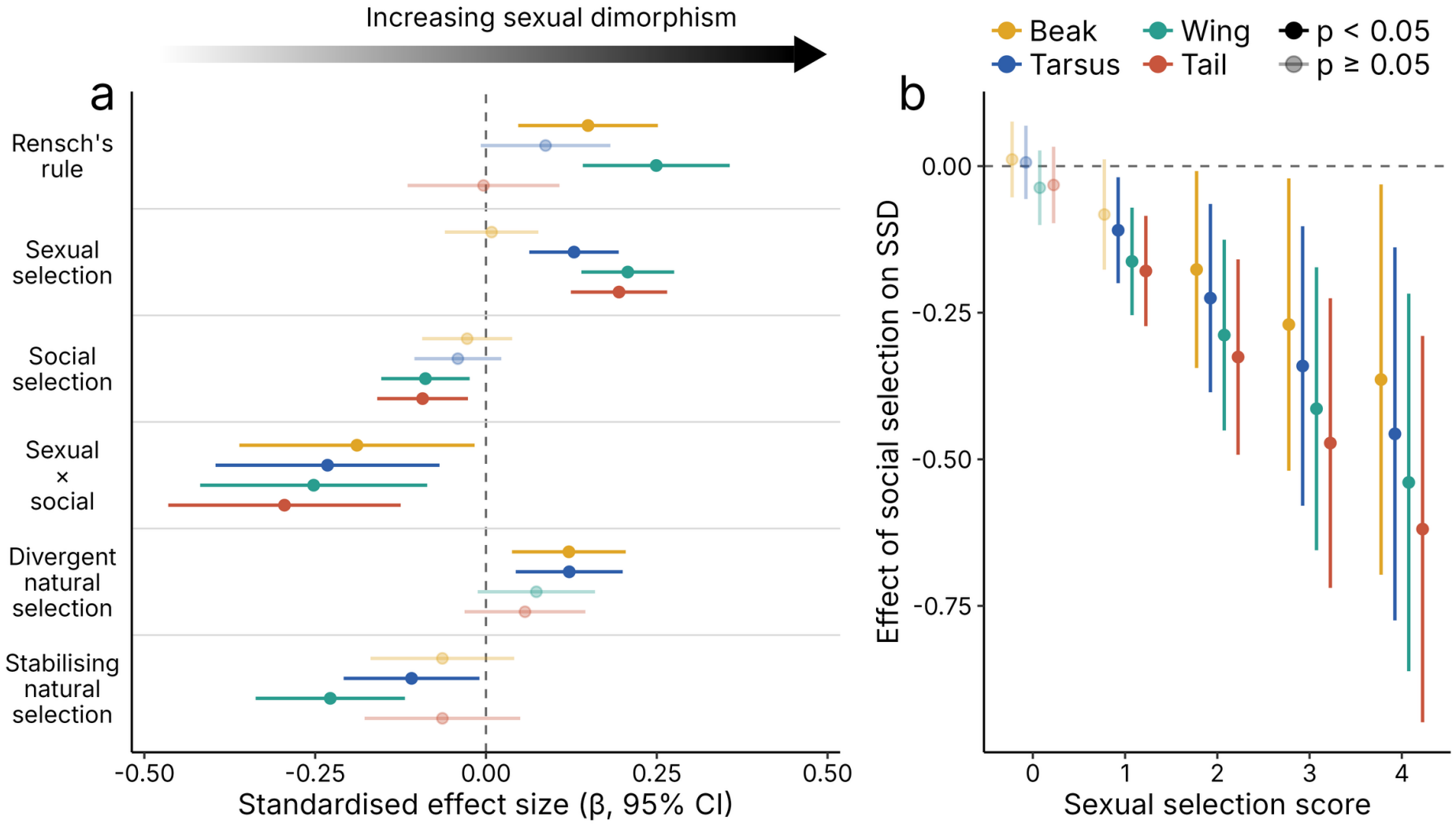
| Predictors of avian sexual size dimorphism (SSD). (a) Effects of sexual, social and natural selection on SSD in beak, tarsus, wing and tail length, estimated from phylogenetic linear models for 9201 bird species. SSD was modelled as an independent response variable for each trait, with sample size dependent on data availability: Beak = 9033, Tarsus = 9139, Wing = 9189, Tail = 9122. Points denote mean effect sizes; bars represent 95% confidence intervals. Significant effects are those where confidence intervals do not overlap zero. Rensch’s rule = body mass; Sexual selection = mating system score; Social selection = index based on strong year-round territoriality; Sexual × social = interaction between mating system and year-round territoriality; Divergent natural selection = trophic resource competition, assumed to be elevated in predators and calculated as the percentage of diet acquired through predation; Stabilising natural selection = aerodynamic constraints on wing morphology estimated by hand-wing index. Models were fitted to 100 trees from McTavish *et al.*^66^; estimates and 95% confidence intervals were pooled across trees. (b) The interaction between social and sexual selection. Points show the estimated effect of year-round territoriality on SSD at each mating system score, from strict monogamy (0) to highly polygamous (4). Effects were derived from the sexual selection x social selection interaction in panel a.

We also found that diet predicted patterns of SSD in trophic traits. Specifically, bird species obtaining more of their diet by predation were significantly more likely to show beak SSD (*β* = 0.121 ± 0.042, *p* = 0.004) and tarsus SSD (*β* = 0.122 ± 0.040, *p* = 0.002). Wing and tail length were also more likely to be dimorphic in predatory species, although these effects were non-significant, and potentially driven by strong female-biased SSD in raptors (Fig. 2a), rather than a pattern found across all predatory birds.

### Constraints on sexual dimorphism

Set against the evidence for sexual selection and trophic competition as two interacting drivers promoting SSD, our analyses also provide support for the role of social competition in reducing SSD. The independent effect of year-round territoriality predicted lower SSD in all four traits, and was significant for wing (β = -0.089 ± 0.033, *p* = 0.007) and tail length (β = -0.093 ± 0.034, *p* = 0.006). More importantly, year-round territoriality interacted with sexual selection in all four traits (beak: β = -0.189 ± 0.088, *p* = 0.032; tarsus: β = -0.232 ± 0.084, *p* = 0.006; wing: β = -0.252 ± 0.085, *p* = 0.003; tail: β = -0.295 ± 0.087, *p* < 0.001; Fig. 4a). When broken down by sexual selection score, year-round territoriality had no detectable effect on SSD in strictly monogamous species, but its negative effect strengthened with the intensity of sexual selection, reaching β = -0.27 to -0.62 in species under the strongest sexual selection (*n* = 62-65 year-round territorial species with sexual selection scores of 3 or 4; Fig. 4b). In other words, social selection weakened the association between sexual selection and SSD. These results were consistent in the conservative dataset for tarsus and wing SSD (Fig. S5), with similar but non-significant trends for beak and tail SSD (*p* = 0.06–0.07), and the main effect of year-round territoriality remained significant for wing and tail SSD.

We also found evidence that natural selection is not only a driver of SSD via trophic competition, but also an evolutionary constraint on SSD, as shown by a significant negative effect of HWI on wing SSD (*β* = -0.228 ± 0.056, *p* < 0.001) and, less substantially, tarsus SSD (β = -0.109 ± 0.051, *p* = 0.032). In other words, species with highly aerial lifestyles have reduced dimorphism in key morphological traits adapted for flight (wing shape) and aerial foraging (short tarsus length). These findings support the idea that optimization of aerodynamics and flight efficiency supersedes selection for morphological sex differences. Finally, we found a statistically significant pattern of allometric scaling between SSD and body mass for beak and wing SSD (Fig. 4; Table S5), with a weaker positive effect on tarsus SSD, and no effect on tail SSD. The avian tail is potentially less constrained by body mass, as can be deduced from the large number of tiny bird species with highly elongated tail feathers.

## DISCUSSION

Our analyses reveal no consistent tendency towards either male or female-biased size dimorphism across the entire avian radiation, contrary to previous findings that males are typically the larger sex in birds^9,21^. Nonetheless, in agreement with previous studies^9,72^, we find that male-biased dimorphism is widespread in some major clades, especially passerines. Our results therefore highlight the importance of sampling sex-differences across multiple clades, including non-passerine families, while accounting for phylogenetic relationships. At this global scale, we have shown that overall patterns of morphological differences between the sexes are shaped by a complex interplay of sexual, natural, and social selection. While the signature of sexual selection on sex differences predominates, both natural and social selection have additional effects as evolutionary drivers and constraints, helping to explain why the strength and direction of avian sex differences vary so widely in both monogamous and polygamous species (Fig. 2).

### Sexual selection

We found that sexual selection was a strong predictor of avian SSD, in alignment with numerous studies across a range of animal taxa^1,8,13–16^. Its effect was strongest in wing length (a proxy for total body size), and tail length (a sexual ornament in many bird species), suggesting that SSD may be shaped by both intra- and inter-sexual selection^10,21^. Some recent studies only find weak relationships between sexual selection and sex differences in birds^7,8,48^, although such cases tend to be limited by narrower taxonomic and ecological sampling. The effect of sexual selection on SSD seems easier to detect in macroevolutionary studies sampling a broader diversity of species and ecological contexts^21,49,73^. Our results indicate that sexual selection is linked to increased SSD regardless of which sex is under stronger sexual selection, with high rates of female-biased SSD consistently observed in polyandrous families. In other words, female-female competition and male choice appear to mediate selection for reversed size dimorphism in sex-role reversed species^22^.

### Intersexual competition for ecological resources

Apart from sexual selection, the only other evidence of an alternative driver of sex differences was the increased SSD in morphological traits of predators, suggesting a role for intraspecific resource competition. We were unable to directly test the hypothesis that competition for food resources drives SSD, so we used an indirect approach assessing how SSD varies across species occupying different trophic levels, based on the assumption that intraspecific competition would be elevated in species acquiring a higher proportion of their diet through predation. The key result is that predatory species showed increased SSD in beak and tarsus length, two traits strongly related to the ability to acquire resources^34,50,51^. This relationship broadly aligns with the hypothesis that carnivores face the greatest challenges in accessing food because living prey is often hard to find and difficult to catch^41,42^, therefore increasing within-pair competition and driving sexual niche divergence^37,61,74^.

The difficulty of capturing enough prey to feed adults and their offspring means that predatory birds tend to occur at relatively low population densities^75^, with biparental care^44^, often defending exclusive pair territories limited by food supply^76^. This means that, unlike many non-territorial and group-territorial bird species, the most significant food competitor each individual predator faces is often its own mate, potentially increasing selection for sexual niche divergence^43^. Our results therefore provide macro-scale support for patterns of sexual niche segregation reported in an array of avian predators, including raptors^48,62^, invertivores^40^, and marine predators^77^.

We note that this result is correlative, making it difficult to determine causality or to rule out alternative hypotheses linking SSD to predation in birds. For instance, some evidence suggests that nest defence may explain reversed size dimorphism in raptors, as larger females are more effective at protecting offspring^7^. However, while certain raptor groups showed extensive female-biased SSD (Fig. 2), we found no significant sex differences in absolute body size (inferred from wing SSD) across all avian predators. This result suggests that the role of female nest defence may be a taxon-specific mechanism driving reversed size dimorphism in some raptorial birds, rather than a viable explanation for the apparent consistent pattern of trophic SSD in predatory species.

More generally, the variation we detect in the effects of predation across traits with different ecological functions strengthens support for the trophic niche divergence hypothesis. While predatory birds show increased SSD in two traits associated with foraging (beak and tarsus length), we find no evidence of increased sex differences in wing or tail length. This weak effect of diet on wing SSD may seem strange, given that overall body mass is known to affect the types of prey that carnivores can access^78^. However, the body mass–prey size relationship tends to be much weaker in invertivores^78,79^, where beak size and shape is potentially more important^40^. Bear in mind that factors relevant to invertivores have dominant effects on our results because invertivores make up over half of the world’s bird species, whereas raptors (specialist vertivores) represent a much smaller proportion of our sample (3.1%). Taken together, these results suggest that dimorphism in trophic traits is not simply a reflection of indirect selection on body size^74^ and that intra-specific foraging niche divergence may contribute to global patterns of SSD in birds^9,20,43^.

### A balance of evolutionary drivers and constraints

Early studies focusing on relatively small samples, such as ∼100 species of New World Blackbirds^72^, concluded that sexual selection is the major driver of SSD without testing most alternative hypotheses. Using increased sample sizes of ∼1000 species, Dunn *et al.*^73^ also recovered mating system as the dominant correlate of size dimorphism, as did Székely *et al.*^21^ based on data from ∼2500 bird species, with SSD estimated for five different morphological traits. The results of Székely *et al.*^21^ differed from our analyses in finding no evidence for alternative hypotheses, although they lacked standardised indices of social and ecological selection, and assembled their data largely from the temperate zone, omitting most tropical species.

We expanded a similar trait-based approach across all birds, revealing broad-scale support for the idea that the effects of sexual selection are regulated by other factors, including alternative drivers and constraints. Our analyses show that year-round territoriality reduces SSD, and that this effect strengthens with the intensity of sexual selection: strong social competition in both sexes had little effect in strictly monogamous species, but strongly reduced SSD in polygamous species (Fig. 4b). Social selection therefore appears to act as a brake on the effects of sexual selection, rather than simply reflecting a lack of sexual selection, perhaps because both sexes benefit from larger size when males and females collaborate over the defence of shared territories^22,23^. In birds, the best evidence of social selection comes from studies linking cooperative territoriality in monogamous species to female elaboration in both song^60,80^ and plumage signals^57,81,82^. The idea that strong social selection on females is a constraint on SSD makes sense in the context of evolutionary selection for female aggression and fighting ability. It is well documented, for example, that social competition in females can drive the evolution of increased ornamentation, weaponry and body size^22,25,26,28,29,83^.

Our results also point to the role of natural selection as a constraint on sex differences in species with high HWI. It seems likely that strong stabilising selection acts on wing morphology to maximise flight efficiency^84^, counteracting any divergent selection that might have otherwise generated sex differences. In addition, any competitive benefits of larger size in species adapted for long or frequent flight ^54^ may be outweighed by the increased energetic demands of additional body mass imposed on larger individuals^64^. For the same reason, heavy morphological weaponry is rare in birds, and virtually absent in clades with a high propensity for flight^33^. This does not suggest that intra-sexual competition is reduced in flight-adapted species. In fact, sexual selection is often accentuated in long-distance migrants with short, intense breeding seasons^44,57,85^. Instead, many migratory species have evolved greater sex differences in colour and song^44,57,80,81^, indicating a possible shift from weaponry and physical aggression to signals of dominance (badges of status) as a byproduct of selection for reduced mass and increased flight efficiency.

### The role of body size

By accounting for the effect of body mass, we show further evidence of weight constraints influencing interspecific variation in SSD. Specifically, we found that larger species were significantly more dimorphic in beak and wing length, with a similar but non-significant effect on tarsus length. Although these patterns broadly align with Rensch’s rule, we did not find that they were limited to male-biased SSD. Instead, we find a global trend towards greater SSD in larger species, regardless of which sex is largest. Our analyses therefore challenge the dominant explanation for Rensch’s rule as an effect of body size constraints in females of larger species, due to a pressure to mature quickly and produce offspring^35^. A possible alternative hypothesis is that the effects of sexual selection on size are accentuated in larger species because physical forms of contest tend to be more effective when body size is greater^86,87^. In support of this idea, our results show that the most dimorphic avian families tend to consist of relatively large-bodied polygamous species, such as emus, ostriches, ducks, jacanas, and bustards (Fig. 2).

The only trait showing no relationship between body size and SSD was tail length. One reason for this is that strong sexual selection on male tail length counteracts the effects of body size outlined in Rensch’s rule and related concepts. For example, many tiny hummingbirds and sunbirds appear monomorphic in most morphological traits, but the sexes can have extreme differences in tail length when males bear elongated tail feathers used in mating displays. The use of elongated or filamentous tail plumes and streamers as sexual signals in smaller or more aerial bird species fits into the same pattern described above, where mating competition is less likely to be mediated by physical aggression, and more likely reflected in signals or ornaments which add little to overall body mass.

Finally, the weak correlations we find between different forms of SSD also challenge the idea that dimorphism in certain traits may be a byproduct of indirect selection for total size^74^. Instead, our results suggest that selection pressures shape morphological SSD in response to unique ecological functions, often driving different outcomes across different body parts, therefore contributing to the many different forms of avian sex differences observed worldwide.

### Caveats and limitations

Our exploration of trophic effects was limited by a shortage of morphological data for many species. For example, the only broadly available measure of trophic SSD was beak length, potentially ignoring important variation in beak width and depth that are known to influence ecological function^34^. To better understand the role of inter-sexual competition in studies of SSD, future research may benefit from a more fine-grained quantification of beak shape and more detailed information on dietary sex differences, which should become more feasible as studies incorporating dietary metabarcoding become increasingly viable for a large number of species^88^.

Another potential drawback of our approach is the relatively high uncertainty in morphological sex differences due to the limited number of specimens used to calculate trait size in each sex. Even in our conservative dataset, we may have over- or under-estimated the SSD of some species when samples contained one or more specimens abnormal in size, inaccurately measured, or with sex incorrectly identified. However, while these factors may reduce explanatory power in our analyses, there are two reasons why they are unlikely to explain our main results. First, this type of uncertainty should be absorbed by sample size, given we are assessing SSD over almost 10,000 species, far more than any previous analysis in any taxonomic group. Second, our analysis of the correlation between length measurements and overall body mass relied on the same data and had a remarkably high correlation (Fig. S1), suggesting that measurement error was relatively minor.

Our analyses are also limited by patchy availability of ecological and behavioural data, meaning that some additional hypotheses explaining avian SSD remain untested. For instance, fecundity selection has been shown to play a significant role in mammalian SSD^35^, but evidence in birds is mixed^9,21^. The data on clutch size and egg mass needed to test this hypothesis are currently unavailable for many bird species, particularly in the tropics. Similarly, sex differences in parental roles has been shown to explain patterns of SSD in some bird species^49^, but detailed information on sex roles is generally lacking at the scale of our analyses. Thus, while our study highlights several factors shaping interspecific variation in SSD, further analyses are required to understand the evolution of SSD in animals.

## CONCLUSIONS

By combining morphological data sampled from 99% of avian families^46^ with global datasets of avian ecology and life history^44,45,58^, our analyses support the longstanding view that sexual selection is the dominant factor explaining variation in SSD^10^. However, the results also reveal that size dimorphism is a multifaceted trait influenced by a complex interplay of selection pressures, including resource competition and social selection. Running our models across four traits allows more nuanced insight, suggesting that sexual selection, natural selection and social selection each play a critical role in determining the extent and direction of sex differences, with effects that vary predictably across different traits according to their ecological or social function.

These findings caution against using body size SSD as an indicator of sexual selection, not only in birds but wherever dimorphism is used to infer behaviour that cannot be observed directly, including in human evolution^3^. They also highlight the importance of matching morphological traits with specific hypotheses in the context of SSD. For example, studies using wing-length SSD need to account for overall body size and aerial lifestyle^54^, both of which modify effects of sexual selection on wing length. Depending on the hypotheses tested, we encourage researchers investigating avian SSD to carefully select relevant morphological traits and to account for a range of alternative hypotheses by including additional predictors extracted from the rich global datasets available for birds^46^. With improved sampling of morphological traits, avian diversity offers an unparalleled opportunity to explore the selection pressures generating sex differences, and the potential role of SSD in shaping an array of eco-evolutionary patterns and processes, including ecological function^89^ and adaptation to environmental change^90^.

## Acknowledgements

We thank staff at the Natural History Museum (Tring) and Muséum National d’Histoire Naturelle (Paris) for assistance accessing specimens. We are also grateful to Patrick Walkden and Ben Warren for their help with logistics and data collection. Credits for species images used in figures: *Erithacus rubecula, Malurus splendens, Falco deiroleucus* and *Turnix velox* by Hilary Burn; *Buteo lineatus* by Ian Willis; *Tetrao urogallus* by Lluís Sanz; *Apus unicolor* by Ian Lewington; *Otis tarda* and *Gymnorhina tibicen* by Norman Arlott; and *Euplectes progne* by Tim Worfolk. This study was funded by a Natural Environment Research Council PhD scholarship to RAB via the Quantitative Methods for Ecology and Evolution Centre for Doctoral Training (NE/P012345/1). The funders had no role in study design, data collection and analysis, decision to publish, or preparation of the manuscript.

## Author contributions

JAT and RAB conceived the study. RAB and JAT collected data. RAB processed data, conducted analyses, and produced figures, with input from ALP and JAT. RAB and JAT wrote the manuscript, with all authors providing comments and giving final permission for publication.

## Competing interests

The authors declare no competing interests.

## Notes

### Competing Interest Statement

The authors have declared no competing interest.

