## Supplementary Materials for "An interplay of sexual, social and natural selection drives global patterns of avian sex differences"


**Barber, R. A. *et al*.**


#### CONTENTS


1. Supplementary Methods

2. Supplementary Tables (S1-S7)

3. Supplementary Figures (S1-S5)

4. Supplementary References


**As a separate excel file:**

**Specimens:** raw beak, tarsus, wing and tail measurements for 72,995 adult specimens of known sex (43,314 males and 29,681 females) from 9214 species, with specimen number, collection, country and measurer.

**Species data:** sex-specific means, sample sizes and SSD for each trait, and the predictor variables used in the models, for 9214 species (9201 with complete ecological data).

### 1. Supplementary Methods

A sampling bias towards male birds has previously been demonstrated in both museum collections[1] and mist netting data from the field[2]. Our dataset contains measurements from both these sources, predominately of museum specimens, with approximately 7% of sampled individuals live-captured in mist nets. In accordance with previous studies, our final dataset was male-biased, with 59.2% of measurements from birds identified as males (Figure S2a). We also found that the proportion of male individuals was associated with the extent of SSD (Figure S2b-e) – a significant relationship in the context of beak and tarsus SSD, but non-significant in wing and tail SSD.

The relationship between the proportion of male individuals and the extent of SSD could be explained by multiple factors. First, museum collectors may preferentially target male individuals in dimorphic species, often because they are more ornamented and colourful. Second, in dimorphic species, males are likely to be more aggressive, territorial or conspicuous than females, making them easier to collect. For example, in many species occurring in higher latitudes, male songbirds are often more territorial and therefore more likely to respond to playback[3], leading to a bias when playback is used to lure species for collection with a shotgun, or a mist-net. This problem is less evident in the tropics where most bird species live, because females in tropical species are often highly territorial[4–6].

A collection bias towards male birds, even one that is stronger in dimorphic species, is not a problem for our analyses because we restrict our sample to those species where enough data are available from both sexes to enable comparison. However, it is possible that a historical bias exists in assigning sex to specimens. In particular, larger specimens may be erroneously labelled as male based on a preconception that males are typically the larger sex. Previous studies have shown that museum specimens are not always sexed correctly, especially in species with plumage monomorphism[7]. While we cannot rule out the occurrence of mis-sexed specimens in our dataset, we believe this is rare because we checked museum labels for evidence of sex such as notes on testes or ovaries, and preferentially measured specimens for which sex was confirmed. We classified specimens as ‘unsexed’ in dubious cases.

To address the issue of male bias in beak and tarsus SSD, we filtered our dataset to remove species with particularly uneven sex ratios (male proportion outside the range of 20% – 80%). After removing these skewed cases, the relationship between male proportion and SSD remained statistically significant for beak and tarsus SSD (Figure S3). However, the effect was weak, with male proportion explaining less than 0.4% of the variance in SSD, both before and after filtering (Figures S2 and S3). Male bias therefore has a negligible influence on our estimates of SSD. Nonetheless, as a precaution, we retained the 20% – 80% filter in our sensitivity analyses.

A second potential source of uncertainty in our analyses is low sample size. Across our full dataset, SSD was estimated from an average of 3.96 individuals per sex, per species. However, 1916 species had fewer than two individuals of one sex for at least one trait. To assess whether this uncertainty influenced our results, we removed these 1916 species along with a further 164 species with skewed sex ratios (as defined above), leaving a morphologically conservative dataset of 7134 species. This dataset was used for sensitivity analyses to determine the robustness of evolutionary models, intercept-only models, and correlations between trait SSDs, all of which are based on morphological data alone. For sensitivity analyses of the ecological correlates of SSD, we generated a fully conservative dataset by additionally excluding species with poor-quality life history scores (certainty score of 1 or 2 for either territoriality or sexual selection), leaving 5104 species.

All analyses use the Clements 2021 taxonomy[8], which matches morphometric data in AVONET[9], sexual selection scores[4], and the phylogeny of McTavish *et al.*[10]. Year-round territoriality was based on scores aligned with the BirdTree taxonomy[11] so we converted territoriality data using the taxonomic crosswalk of Barber *et al.*[4], following the same rules used for the sexual selection scores. That is, species split since BirdTree inherit the score of their parent species, and species lumped since BirdTree take the score of the nominate parent (or of the same-named parent where there is a complex mapping of multiple species in both taxonomies). Territoriality was then converted into a binary variable, comparing species with strong year-round territoriality (1) against non-territorial species and those with weak or seasonal territoriality (0). Strong social selection on both sexes is pervasive in the first category (1) and largely absent in the latter category (0).

#### Supplementary analyses

We repeated our three core morphological analyses using the conservative dataset described above ($n$ = 7134 species). First, we refitted evolutionary models of SSD; the lambda model again provided the best fit for all four traits (Table S3), consistent with the full-dataset results. Second, one-sample t-tests and phylogenetic intercept-only models returned estimates of mean SSD that were effectively unchanged from those obtained using the full dataset (Table S4), confirming that our finding of no consistent directional bias in avian SSD is robust to variation in data quality. Third, between-trait correlations in SSD remained statistically significant and were only marginally higher than in the full-dataset analyses (maximum change from 0.42 to 0.45; Figure S4).

To ascertain if data quality impacted our inferences on the ecological correlates of SSD, we refitted the phylogenetic models predicting SSD using the fully conservative dataset ($n$ = 5104 species). Results were qualitatively similar (Table S6; Figure S5). Year-round territoriality had negative main effects on wing and tail SSD, diet (predation) was associated with higher wing SSD, and hand-wing index (HWI) reduced tail SSD. In addition, the interaction between sexual selection and year-round territoriality remained significant for tarsus and wing SSD, with similar but non-significant trends for beak and tail SSD ($p$ = 0.06–0.07). The variation explained by these models was slightly higher (Table S7), likely reflecting the reduction in noise associated with excluding lower-certainty records.

### 2. Supplementary Tables

**Table S1 | Mean estimates of sexual size dimorphism (SSD) across four morphological traits representing different ecological functions.** Estimates of mean SSD were generated using both phylogenetic and non-phylogenetic methods to test significant differences from zero. 95% confidence intervals for both models are shown in brackets. Phylogenetic estimates are from intercept-only phylogenetic models fitted to each of 100 trees from McTavish *et al.*[10], with estimates and 95% confidence intervals pooled across trees; $\lambda$ is the mean across trees.

| Trait | $N$ | Non-phylogenetic | Phylogenetic | $\lambda$ |
| --- | --- | --- | --- | --- |
| Beak | 9045 | 0.024 (0.023 – 0.026) | 0.012 (-0.046 – 0.071) | 0.59 |
| Tarsus | 9152 | 0.023 (0.022 – 0.025) | 0.020 (-0.026 – 0.066) | 0.46 |
| Wing | 9202 | 0.028 (0.027 – 0.029) | 0.017 (-0.030 – 0.064) | 0.71 |
| Tail | 9135 | 0.042 (0.039 – 0.044) | 0.031 (-0.100 – 0.161) | 0.77 |

**Table S2 | Assessing the fit of evolutionary models of sexual size dimorphism.** AICc values used to assess potential evolutionary models of avian sexual size dimorphism (SSD). Each evolutionary model was assessed across all four morphological SSDs, with sample size dependent on data availability: Beak = 9045, Tarsus = 9152; Wing = 9202; Tail = 9135. Both directional (D) and absolute (A) dimorphism were assessed for model fit (see Methods for a description of their calculation). Models were fitted with the R package *phylolm*[12] on one of the 100 randomly sampled trees from McTavish *et al.*[10], with the lowest values representing the best performing models (denoted with an asterisk). No alternative model was within a contestable distance (< 4 AICc), suggesting high certainty in lambda models of evolution for subsequent analysis.

| Trait | BM | Lambda | OU | EB | Kappa | Delta |
| --- | --- | --- | --- | --- | --- | --- |
| Beak (D) | -14956 | -23769* | -21362 | -14954 | -21059 | -15560 |
| Tarsus (D) | -13329 | -24253* | -21727 | -13327 | -21139 | -13970 |
| Wing (D) | -21426 | -32081* | -28453 | -21424 | -29819 | -22070 |
| Tail (D) | -7629 | -15271* | -13304 | -7627 | -13753 | -8220 |
| Beak (A) | 34363 | 24833* | 26629 | 34365 | 27886 | 33745 |
| Tarsus (A) | 36239 | 24980* | 27502 | 36241 | 28046 | 35591 |
| Wing (A) | 35150 | 24575* | 27163 | 35152 | 27091 | 34508 |
| Tail (A) | 32100 | 24573* | 26084 | 32102 | 26610 | 31514 |

**Table S3 | Assessing the fit of evolutionary models of sexual size dimorphism with a morphologically conservative dataset.** AICc values used to assess potential evolutionary models of avian sexual size dimorphism (SSD). Each evolutionary model was assessed across all four morphological traits, using a morphologically conservative dataset of 7134 species. Both directional (D) and absolute (A) dimorphism were assessed for model fit (see Methods). Models were fitted with the R package *phylolm*[12] on one of the 100 randomly sampled trees from McTavish *et al.*[10], with the lowest values representing the best performing models (denoted with an asterisk). No alternative model was within a contestable distance (< 4 AICc), suggesting high certainty in lambda models of evolution for subsequent analysis.

| Trait | BM | Lambda | OU | EB | Kappa | Delta |
| --- | --- | --- | --- | --- | --- | --- |
| Beak (D) | -14864 | -19870* | -18229 | -14862 | -17891 | -15326 |
| Tarsus (D) | -13576 | -20121* | -18705 | -13574 | -17873 | -14075 |
| Wing (D) | -20028 | -25675* | -23459 | -20026 | -24147 | -20512 |
| Tail (D) | -6876 | -11877* | -10482 | -6874 | -10922 | -7348 |
| Beak (A) | 24463 | 19086* | 19943 | 24465 | 21330 | 23989 |
| Tarsus (A) | 26405 | 18964* | 20436 | 26407 | 21202 | 25884 |
| Wing (A) | 25235 | 18658* | 20250 | 25237 | 20427 | 24728 |
| Tail (A) | 23900 | 19155* | 20144 | 23902 | 20567 | 23438 |

**Table S4 | Mean estimates of sexual size dimorphism across birds using a morphologically conservative dataset.** Mean sexual size dimorphism (SSD) for all birds was estimated across four morphological traits, using a morphologically conservative dataset of 7134 species. Estimates of mean SSD were generated using both phylogenetic and non-phylogenetic methods to test significant differences from zero; 95% confidence intervals are shown in brackets. Phylogenetic estimates come from intercept-only lambda models fitted to each of 100 trees from McTavish *et al.*[10].

| **Trait** | **Non-phylogenetic** | **Phylogenetic** | $\lambda$ |
| --- | --- | --- | --- |
| Beak | 0.025 (0.024 – 0.027) | 0.020 (-0.041 – 0.082) | 0.65 |
| Tarsus | 0.024 (0.023 – 0.026) | 0.017 (-0.032 – 0.067) | 0.54 |
| Wing | 0.029 (0.028 – 0.030) | 0.006 (-0.044 – 0.057) | 0.76 |
| Tail | 0.045 (0.042 – 0.048) | 0.045 (-0.196 – 0.186) | 0.80 |

**Table S5 | Ecological predictors of avian sexual size dimorphism.** Each morphometric SSD was modelled as an independent response variable, with sample size dependent on data availability: Beak = 9033, Tarsus = 9139; Wing = 9189; Tail = 9122. Asterisks denote significant effects ($p < 0.05$). Continuous predictors were scaled by two standard deviations (to a mean of zero and a standard deviation of 0.5), and year-round territoriality was centred. Models were fitted to each of 100 trees from McTavish *et al.*[10], and estimates were pooled across trees. Rensch’s rule = body mass (log); Sexual selection = mating system score; Social selection = strong year-round territoriality (1) compared with none, weak or seasonal territoriality (0); Sexual × social = interaction between mating system and social selection; Divergent natural selection = percentage of the diet acquired through predation (invertebrates, vertebrates and aquatic prey); Stabilising natural selection = hand-wing index.

| **Rensch’s rule** | **Estimate** | **SE** | **p** |
|---|---|---|---|
| Beak | 0.149* | 0.052 | 0.004 |
| Tarsus | 0.087 | 0.048 | 0.071 |
| Wing | 0.249* | 0.055 | < 0.001 |
| Tail | -0.004 | 0.057 | 0.950 |
| **Sexual selection** | | | |
| Beak | 0.008 | 0.035 | 0.812 |
| Tarsus | 0.129* | 0.033 | < 0.001 |
| Wing | 0.208* | 0.035 | < 0.001 |
| Tail | 0.195* | 0.036 | < 0.001 |
| **Social selection** | | | |
| Beak | -0.028 | 0.034 | 0.412 |
| Tarsus | -0.041 | 0.032 | 0.204 |
| Wing | -0.089* | 0.033 | 0.007 |
| Tail | -0.093* | 0.034 | 0.006 |
| **Sexual × social** | | | |
| Beak | -0.189* | 0.088 | 0.032 |
| Tarsus | -0.232* | 0.084 | 0.006 |
| Wing | -0.252* | 0.085 | 0.003 |
| Tail | -0.295* | 0.087 | < 0.001 |
| **Divergent natural selection** | | | |
| Beak | 0.121* | 0.042 | 0.004 |
| Tarsus | 0.122* | 0.040 | 0.002 |
| Wing | 0.074 | 0.044 | 0.092 |
| Tail | 0.057 | 0.045 | 0.206 |
| **Stabilising natural selection** | | | |
| Beak | -0.064 | 0.054 | 0.234 |
| Tarsus | -0.109* | 0.051 | 0.032 |
| Wing | -0.228* | 0.056 | < 0.001 |
| Tail | -0.064 | 0.058 | 0.272 |

**Table S6 | Ecological predictors of avian sexual size dimorphism using a fully conservative dataset.** Estimated mean effect sizes from phylogenetically controlled linear models predicting SSD, using a fully conservative dataset of 5104 species (see Supplementary Methods). Asterisks denote significant effects ($p < 0.05$). Continuous predictors were scaled by two standard deviations (to a mean of zero and a standard deviation of 0.5), and year-round territoriality was centred. Models were fitted to each of 100 trees from McTavish *et al.*[10], and estimates were pooled across trees. Rensch’s rule = body mass (log); Sexual selection = mating system score; Social selection = strong year-round territoriality (1) compared with none, weak or seasonal territoriality (0); Sexual × social = interaction between mating system and social selection; Divergent natural selection = percentage of the diet acquired through predation (invertebrates, vertebrates and aquatic prey); Stabilising natural selection = hand-wing index.

| **Rensch’s rule** | **Estimate** | **SE** | **p** |
| --- | --- | --- | --- |
| Beak | 0.198* | 0.067 | 0.003 |
| Tarsus | 0.099 | 0.064 | 0.121 |
| Wing | 0.336* | 0.070 | < 0.001 |
| Tail | 0.086 | 0.071 | 0.224 |
| **Sexual selection** | | | |
| Beak | 0.031 | 0.045 | 0.485 |
| Tarsus | 0.200* | 0.043 | < 0.001 |
| Wing | 0.311* | 0.044 | < 0.001 |
| Tail | 0.270* | 0.046 | < 0.001 |
| **Social selection** | | | |
| Beak | -0.040 | 0.045 | 0.373 |
| Tarsus | -0.067 | 0.044 | 0.129 |
| Wing | -0.118* | 0.044 | 0.007 |
| Tail | -0.109* | 0.045 | 0.016 |
| **Sexual × social** | | | |
| Beak | -0.218 | 0.117 | 0.063 |
| Tarsus | -0.263* | 0.115 | 0.022 |
| Wing | -0.257* | 0.115 | 0.025 |
| Tail | -0.212 | 0.117 | 0.071 |
| **Divergent natural selection** | | | |
| Beak | 0.120* | 0.053 | 0.024 |
| Tarsus | 0.136* | 0.051 | 0.008 |
| Wing | 0.109* | 0.054 | 0.043 |
| Tail | 0.089 | 0.055 | 0.107 |
| **Stabilising natural selection** | | | |
| Beak | -0.086 | 0.071 | 0.224 |
| Tarsus | -0.204* | 0.069 | 0.003 |
| Wing | -0.334* | 0.073 | < 0.001 |
| Tail | -0.154* | 0.075 | 0.039 |

**Table S7 | The variation in sexual size dimorphism explained by ecology and phylogeny.** Partial $R^2$ and lambda ($\lambda$) values for the phylogenetic linear models in Tables S5 and S6, for the full dataset and the fully conservative dataset (5104 species; see Supplementary Methods). $R^2$ values are likelihood-based [13], partitioned into the variation explained by phylogeny and by the predictors, and converted into percentages for ease of interpretation. Values are averaged over 20 of the 100 randomly sampled trees from McTavish *et al.*[10].

| **Trait** | ***$R^2$ Total*** | ***$R^2$ Phylogeny*** | ***$R^2$ Predictors*** | **$\lambda$** |
| --- | --- | --- | --- | --- |
| **All data** | | | | |
| Beak | 9.1% | 6.8% | 0.3% | 0.42 |
| Tarsus | 11.0% | 7.5% | 0.6% | 0.34 |
| Wing | 16.7% | 13.2% | 1.2% | 0.56 |
| Tail | 14.7% | 11.0% | 0.8% | 0.62 |
| **Conservative** | | | | |
| Beak | 10.7% | 7.2% | 0.4% | 0.46 |
| Tarsus | 12.8% | 8.1% | 1.1% | 0.41 |
| Wing | 20.0% | 14.1% | 2.5% | 0.61 |
| Tail | 16.5% | 10.8% | 1.3% | 0.62 |

### 3. Supplementary Figures

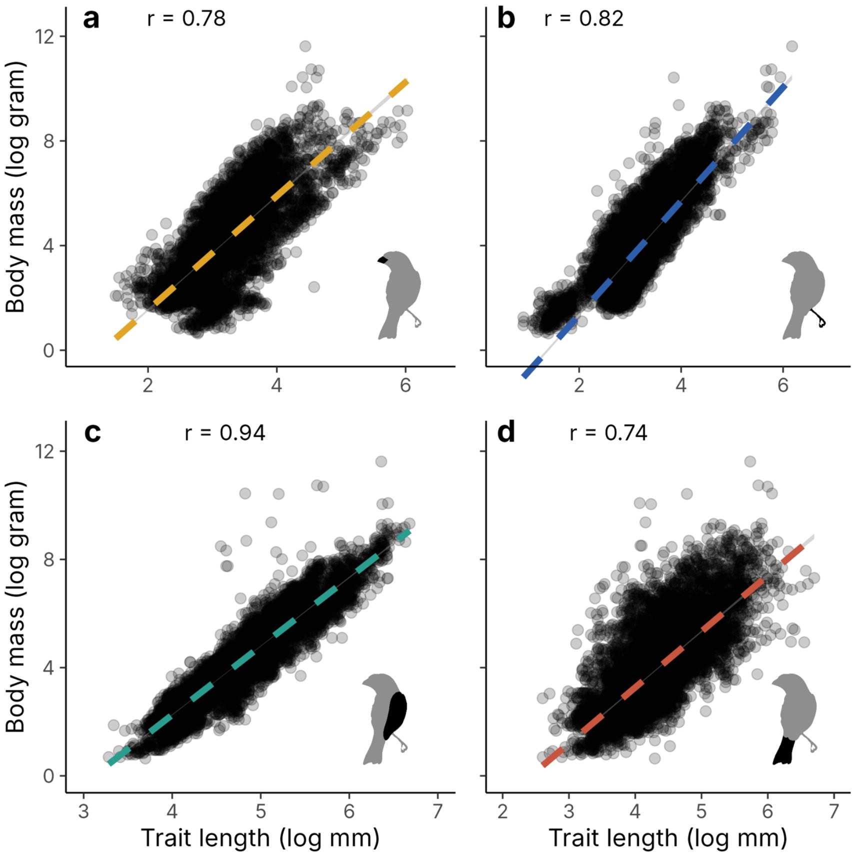


**Fig. S1 | The relationship between body mass and trait size.** The relationship between mean trait size (log millimetres) and body mass (log grams) across birds, for (a) beak length, (b) tarsus length, (c) wing length, and (d) tail length. For each trait, the strength of association with body mass was calculated using Pearson’s correlation coefficients shown in the upper left corner of each panel, with sample size dependent on data availability: Beak = 9160, Tarsus = 9191; Wing = 9197; Tail = 9186.

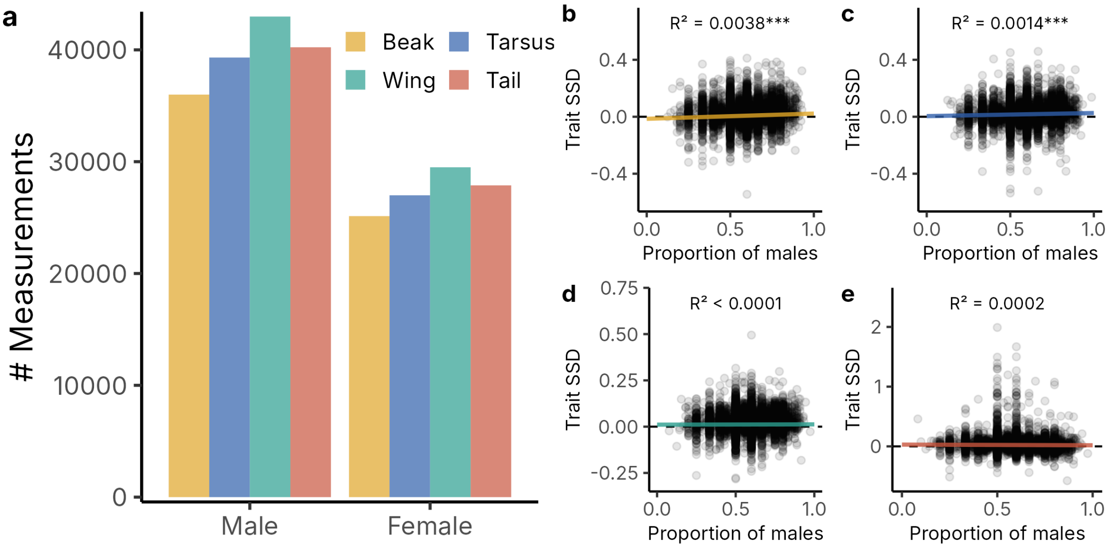


**Fig. S2 | Sex bias in bird specimens and its effect on sexual size dimorphism.** Panel a) shows the absolute number of trait measurements used to calculate SSD across all species. The relationship between the proportion of males used to calculate SSD and the strength of SSD are shown for four traits: b) Beak c) Tarsus d) Wing e) Tail. Coloured lines show the relationship between male proportion and SSD, after accounting for phylogenetic relationships with a lambda model of evolution. The $R^2$ for each phylogenetic model are shown at the top of each panel. Significant relationships are denoted with an asterisk. Models were fitted on one tree from McTavish *et al.*[10].

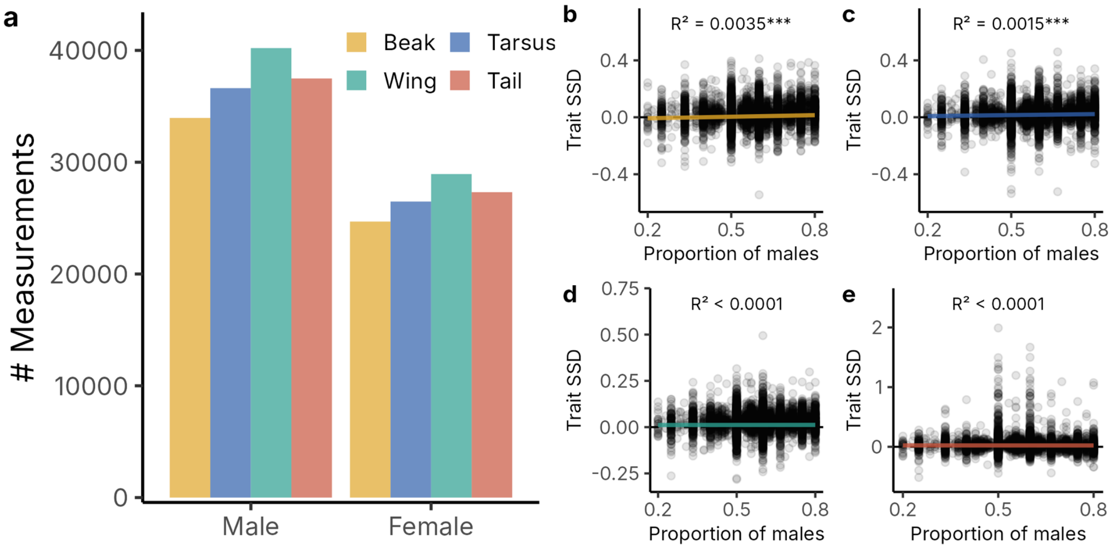


**Fig. S3 | Sex bias in bird specimens and its effect on sexual size dimorphism, after removing skewed species.** Results show the effect of a sex bias in avian specimens, after removing species with a proportion of males outside the range of 20% - 80%. Panel a) shows the absolute number of trait measurements used to calculate SSD across all species. The relationship between the proportion of males used to calculate SSD and the strength of SSD are shown for four traits: b) Beak c) Tarsus d) Wing e) Tail. Coloured lines show the relationship between male proportion and SSD, after accounting for phylogenetic relationships with a lambda model of evolution. The $R^2$ for each phylogenetic model are shown at the top of each panel. Significant relationships are denoted with an asterisk. Models were fitted on one tree from McTavish *et al.*[10].

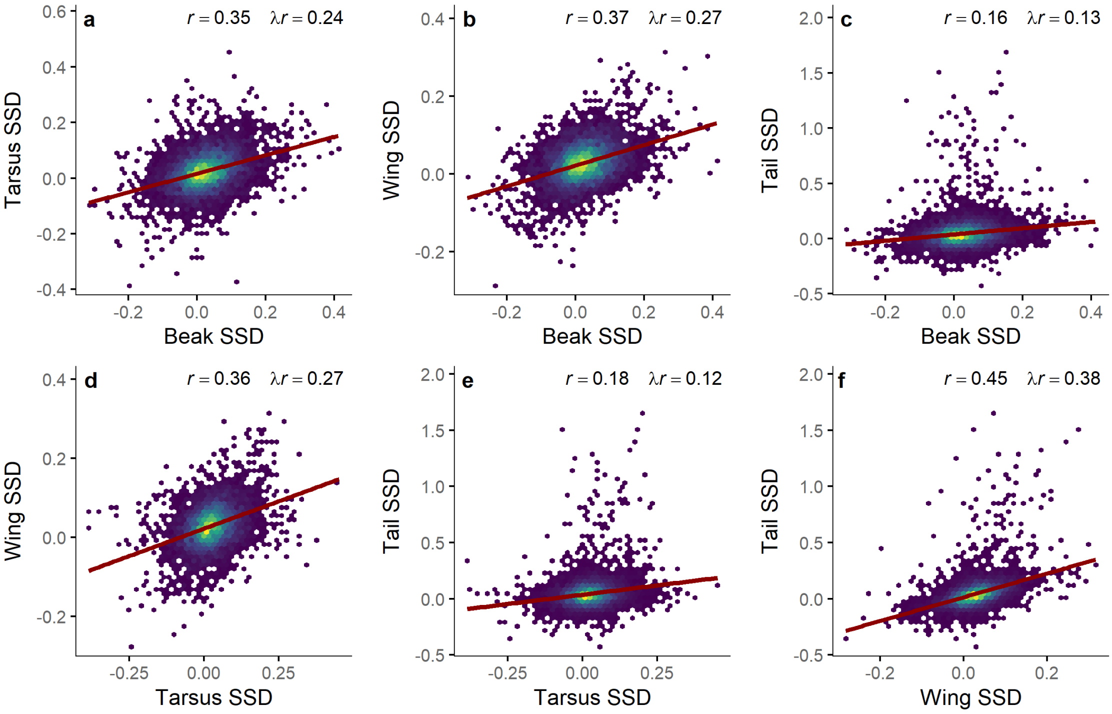


**Fig. S4 | The correlation between different forms of avian sexual size dimorphism (SSD) using a morphologically conservative dataset.** Scatter plots show the relationship between each pair of traits across 7134 avian species, coloured by the density of species. Red lines show linear regressions of x on y for each pair. Two correlation coefficients were calculated, one using raw SSD (r), and the other accounting for phylogenetic relationships between species ($\lambda r$). Phylogenetic correlations were averaged across 100 trees from McTavish *et al.*[10]. To aid visualisation, two species (*Euplectes progne* and *Nisaetus cirrhatus*) were removed from scatter plots as outliers, although they are included in the calculation of correlation statistics.

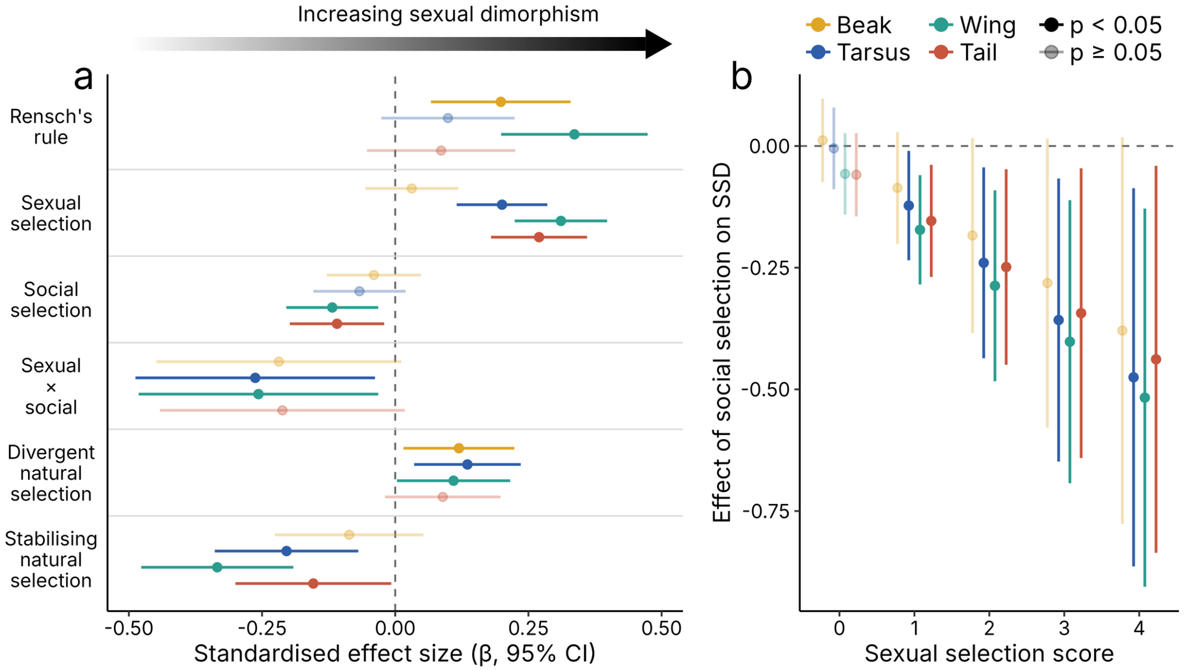



**Fig. S5 | Predictors of sexual size dimorphism (SSD) across birds, using a fully conservative dataset.** (a) Effect sizes were estimated from phylogenetic linear models quantifying sex differences in beak, tarsus, wing, and tail length for 5104 bird species. Points denote mean effect sizes; bars represent 95% confidence intervals. Faded points are non-significant ($p \geq 0.05$). Rensch’s rule = body mass; Sexual selection = mating system score; Social selection = strong year-round territoriality; Sexual × social = interaction between mating system and social selection; Divergent natural selection = trophic resource competition, assumed to be elevated in predators and calculated as the percentage of diet acquired through predation; Stabilising natural selection = aerodynamic constraints on wing morphology, estimated by hand-wing index. Continuous predictors were scaled by two standard deviations. Models were fitted to each of 100 trees from McTavish *et al.*[10], and estimates and 95% confidence intervals were pooled across trees. (b) The interaction between social and sexual selection. Points show the estimated effect of year-round territoriality on SSD at each mating system score, from strict monogamy (0) to highly polygamous (4). Effects were derived from the sexual selection × social selection interaction in panel a.
